# AI compression of natural soundscapes while preserving species detectability

**DOI:** 10.64898/2026.12.27.776998

**Authors:** Seraphina Korompis, Sam Orchard, Sarab Sethi

## Abstract

Data on the distributions and dynamics of animals is essential for conservation, biosecurity, agriculture, and more. Passive acoustic monitoring (PAM) has emerged as a powerful approach to collect such data, enabling continuous large-scale insights to be derived from networks of autonomous sensors. However, the vast size of raw audio data poses substantial challenges, from on-device storage and wireless transmission to the long-term management, archiving, and sharing of datasets. Lossy audio compression offers a potential solution, reducing dataset sizes dramatically without deleting any files. Recently, neural audio codecs have demonstrated extremely efficient and high-quality audio compression for speech and music data, but how they perform on PAM data and impact downstream analyses has not been explored. Here we investigated the performance of neural (EnCodec, DAC) and conventional (MP3, Opus) lossy codecs on three labelled PAM datasets: (i) 42 anuran species across tropical forests in Brazil, (ii) one lemur species in a sub-humid rainforest in Madagascar, and (iii) 81 bird species in a temperate forest in USA. We evaluated both reconstruction fidelity and the impact on downstream ecological analyses using BirdNET-based species detection models. All codecs reduced species detection performance relative to uncompressed audio, though the magnitude of degradation varied across codecs, bitrates, datasets, and species. Across all datasets, conventional codecs performed better at high bitrates, while neural codecs outperformed them at lower bitrates (≤ 8 kbps). Complex tropical soundscapes were more impacted by compression than temperate soundscapes, especially at low bitrates. Transfer-learned classifiers showed substantially greater robustness to compression than pre-trained detectors, and training classifiers on compressed audio recovered up to 86% of the performance lost at the lowest bitrates. Our results and recommendations pave the way for neural audio compression models to be used at scale, without compromising on the fidelity or ecological value of PAM datasets.

**Author Summary:** Recording the sounds of nature allows us to track how animal populations move and respond to pressures across large areas and over long periods with minimal disturbance. However, the amount of data collected by networks of audio recorders can quickly become difficult and expensive to transmit, host, and manage. Using recordings of frogs in Brazil, lemurs in Madagascar, and birds in the USA, we tested whether cutting-edge AI compression approaches – designed for speech and music data – could be used to reduce the size of natural soundscape recordings. We found that AI compression outperformed established compression approaches (e.g., MP3) when audio was compressed very heavily. Although all compression approaches tested made animal calls harder to detect, we found that refining downstream analyses helped recover most of the lost performance. Our findings give researchers and practitioners guidance on how to manage the size and complexity of large audio datasets without losing the ecological value of the raw data.

## 1 Introduction

Data on the spatial distribution, temporal activity patterns, and behaviours of animal species is fundamental to conservation, biosecurity, agriculture, and more, yet collecting such data at scale remains a critical challenge (1). Passive Acoustic Monitoring (PAM) is rapidly emerging as one of the most scalable approaches to biodiversity monitoring. PAM involves the deployment of networks of (semi-)autonomous recording units (ARUs) that collect species observation data across spatial and temporal scales that would not be feasible with traditional expert-led surveys (2). Paired with automated analyses which detect and identify species from their vocalisations, PAM can deliver large-scale, rapid, and near real-time biodiversity insights (3).

A significant challenge for many large-scale PAM deployments is the sheer volume of raw data produced by ARUs (2). On the monitoring device itself, audio recordings fill available storage rapidly, especially at high sample rates (4), and transmitting raw audio from remote devices is constrained by finite communications bandwidth and device power budgets (2,5,6). Once data is collected, long-term management and storage of large acoustic datasets comes with substantial financial and environmental costs that continue indefinitely (7). The size of stored datasets also complicates data analysis and sharing, as even simple tasks such as uploading and downloading audio at scale can quickly become complex and costly – especially when using commercial cloud providers.

Partial solutions for managing large volumes of PAM data exist, but compromises are necessary. To sidestep the challenge of data storage and transmission from ARUs, data can be physically offloaded from devices regularly during deployments. However, this approach is cumbersome, logistically challenging, and limits the scale and reach of PAM networks (2). Analysing audio at the edge and only transmitting the results (e.g., when and where a species was detected) reduces data payload sizes dramatically, but the loss of audio data means detections cannot be verified, nor can audio be reanalysed in the future (8,9). Retaining only audio clips corresponding to positive detections can provide some data transparency but missed detections and information on non-target species are still irretrievably lost (6). Lossless audio compression approaches (e.g., FLAC) reduce file sizes without discarding any information but can achieve only modest compression ratios (10). Lossy audio compression offers a middle ground which can retain full audio datasets while significantly reducing storage burdens, though at the cost of degradation in quality of the audio.

Widely used lossy audio codecs such as MP3 and Opus reduce file sizes through psychoacoustic masking, discarding audio components imperceptible to the human ear (11,12). MP3 is a legacy codec and benefits from widespread software and hardware support (including in many ARUs) (11). Opus is a more recent codec designed for efficient low-latency transmission of speech and general audio, widely adopted by voice and video streaming platforms. Prior work has shown that the impact of conventional lossy codecs on downstream analysis is context dependent. Araya-Salas et al. (13) found that MP3 compression alters measurements of acoustic properties such as peak frequency, with minor mean deviation but high variability across measurements, making these measurements less reliable. For soundscape classification, Heath et al. (14) found that MP3 compression had a minor impact on the ability of machine learning embeddings to separate soundscapes, although it had a major impact on analytical indices. For automated species vocalisation identification, MacPhail et al. (15) found that MP3 compression, even at a moderately high bitrate of 96 kbps, reduced both precision and recall, with lower confidence scores assigned to detections. Together, these findings suggest that psychoacoustic masking discards information that may be ecologically relevant for fine-grained bioacoustic tasks even at moderately high bitrates.

Neural audio codecs take a fundamentally different approach to lossy compression. Rather than discarding information based on hand-crafted psychoacoustic models, they use large and varied audio datasets to learn general low-dimensional latent representations of audio (16,17). Using this approach, neural codecs can achieve substantially higher compression ratios than perceptual compression codecs. However, PAM datasets differ from the datasets used to train existing cutting-edge neural codecs, which are typically dominated by human speech and music. PAM soundscapes can contain a mixture of biophonic (animal sounds), geophonic (non-biological natural sounds), and anthrophonic (human-made noises) acoustic signals, captured passively in uncontrolled outdoor environments (18). This results in recordings with unusually low signal-to-noise ratios containing sound events from many overlapping sources simultaneously (19,20). Whether the exceptional performance of neural codecs on speech and music generalises to PAM data remains an open question, as does whether they offer meaningful advantages over conventional codecs such as MP3 and Opus at comparable bitrates. Furthermore, how artefacts introduced by neural codecs impact the accuracy and reliability of the downstream species detection models used to derive ecological evidence from PAM surveys also remains untested.

In this study, we explore how two widely used neural audio codecs (EnCodec and Descript Audio Codec) perform when applied to PAM data, using two conventional lossy codecs (MP3, Opus) as baselines. We perform experiments using three diverse labelled PAM datasets spanning different focal taxa and habitats: (i) 42 anuran species across tropical forests in Brazil, (ii) one lemur species in a sub-humid rainforest in Madagascar, and (iii) 81 bird species in a temperate forest in USA. We then evaluate the impact of neural codecs on the most common downstream use of PAM data; to automatically detect and identify species from their vocalisations using CNN classification models. Finally, we explore whether transfer learning species classification models using compressed audio can mitigate compression-induced performance losses.

## 2 Materials and methods

### Datasets

Three PAM datasets were selected to evaluate neural codec compression across diverse ecological contexts and taxa (Table 1). Selection prioritised datasets with strong human expert annotations and acoustic variation in recording environment and vocalisations across taxonomic groups.

**Table 1.** Summary of passive acoustic monitoring datasets used in this study.

| **Dataset** | **Taxa** | **Location** | **Native SR** | **Channels** | **Duration** | **Annotation type** |
|---|---|---|---|---|---|---|
| **Northeastern Birds** | Birds<br>(81 species) | Ithaca, NY, USA | 32 kHz | Mono | 285 h | Time-frequency bounding boxes |
| **AnuraSet** | Anurans<br>(42 species) | Atlantic Forest and Cerrado, Brazil | 22 kHz | Stereo (raw)<br>Mono (pre-processed) | ~ 27 h | Temporal bounds (strong); clip-level multilabel (weak) |
| **Lemur** | Lemur<br>(binary) | Ranomafana, Madagascar | 16, 32, 48 kHz | Mono | ~ 60 h | Time-frequency bounding boxes |

#### Northeastern Birds

The Northeastern Birds (21) dataset contains 285 one-hour-long soundscape recordings collected by the Cornell Lab of Ornithology in a bird sanctuary in Ithaca, NY, USA. Recordings were made using 30 SWIFT recorders, originally recorded at 48 kHz and then resampled to 32 kHz. The labelled dataset was made by randomly selecting one 1-hour file from one of the 30 different recording units for each hour of one day per week between February and Aug 2017. Ten expert ornithologists provided 50,760 strong time and frequency bounding box labels for 81 different bird species from the Northeastern USA. Annotators were asked to box every bird call they could recognise, ignoring those that were too faint. If a call could not be recognised, the sound was marked as unknown.

#### AnuraSet

AnuraSet (19) contains approximately 27 hours of audio collected from four monitoring sites spanning two tropical biomes, the Atlantic Forest and Cerrado, both in Brazil. Recordings were made using SM4 acoustic sensors deployed at the edge of water bodies, sampled at 22.05 kHz. Herpetologists provided annotations across 42 anuran species. The dataset is available in two forms. The raw recordings are one-minute WAV files containing strong labels specifying the temporal bounds of individual calls, which we used for reconstruction quality evaluation to reflect codec performance on unprocessed PAM data. The pre-processed version contains 93,378 three-second audio clips with weak multilabel annotations indicating species presence or absence per clip. The dataset was partitioned into 62,191 training and 31,187 test clips using a 70/30 split applied at the one-minute recording level with iterative stratification to avoid data leakage between splits. We used the pre-processed version to train and evaluate the transfer-learned classifiers.

#### Lemur

The Lemur (22) dataset contains approximately 60 hours of audio collected at Mangevo, a sub-humid rainforest site in Ranomafana National Park, southeast Madagascar. Recordings were made between May 2019 and November 2020. Recordings were collected using three recorder configurations deployed at the same site: Song Meter S4A recorders (16 kHz), SWIFT recorders at 32 kHz (Swift1), and SWIFT recorders at 48 kHz (Swift2). The dataset targets the critically endangered Black-and-White Ruffed Lemur (*Varecia variegata*), with manually verified presence and absence annotations provided as time-frequency bounding boxes.

### Conventional audio codecs

We selected two conventional lossy audio codecs as baselines; MP3 as the most widely used lossy audio codec and Opus as a more modern codec designed for high quality and efficient low-latency transmission. We selected a range of bitrates that both allowed comparisons with neural codecs and with published literature.

#### MP3

We evaluated MP3 at constant bitrates (CBR) of 8, 16, and 24 kbps using the LAME encoder via the pydub library (23,24). LAME automatically selects an appropriate sample rate and resamples audio accordingly prior to encoding.

#### Opus

We evaluated Opus (libopus 1.3) at constant bitrates of 8, 14, and 24 kbps. Opus was encoded using FFmpeg with the libopus encoder, operating at an internal sample rate of 48 kHz (12).

### Neural audio codecs

We selected two widely used neural codecs. EnCodec (16) was chosen as the foundational neural audio codec, adopting residual vector quantisation (RVQ) as introduced in Zeghidour et al. (25). Descript Audio Codec (DAC) was chosen as a state-of-the-art successor, demonstrating consistently superior reconstruction quality to EnCodec at lower bitrates on standard benchmarks (17).

#### EnCodec

EnCodec (16) is a convolutional encoder-decoder, with encoder output quantised using RVQ. The encoder first processes raw audio waveforms through a series of strided convolutional blocks, producing 75 latent vectors per second of audio (one per 13.3 ms frame), each of dimension 128, with no overlap between frames. RVQ then quantises each latent vector by selecting the closest matching entry from a learned lookup table containing 1024 entries (codebook). The residual between the original latent vector and its quantised approximation is then quantised by a second codebook, and this process repeats for each subsequent codebook, with each step reducing the remaining approximation error. The output of RVQ is a sequence of *N* discrete integer indices per frame, where *N* is the number of active codebooks determined by the target bitrate, yielding 75*N* indices per second of audio. Each index references one of 1,024 codebook entries and requires 10 bits to store. A single trained model supports multiple target bitrates by varying the number of active RVQ codebooks at inference time. Using more codebooks retains more information at the cost of higher bitrate.

We used the same EnCodec configuration as evaluated in the DAC paper, which benchmarked EnCodec alongside DAC and Opus, to enable direct comparison of reconstruction quality on PAM data against published performances on speech, music, and environmental sounds. We used the 24 kHz monophonic model with *n_q_* ∈ {2,4,8,16,32} codebooks, corresponding to bitrates of 1.5, 3.0, 6.0, 12.0, and 24.0 kbps respectively.

#### Descript Audio Codec (DAC)

DAC (17) shares the same RVQ convolutional encoder-decoder architecture as EnCodec but introduces architectural improvements including periodic activations and improved codebook utilisation. As with EnCodec, compression level is controlled by the number of active codebooks *n_q_*.

This study uses the 44.1 kHz monophonic model with a frame rate of 86 Hz, evaluating *n_q_* ∈ { 2,3,6,9}, corresponding to approximate bitrates of 1.78, 2.67, 5.33, and 8.00 kbps respectively, matching the configuration evaluated in Kumar et al. (17) to enable direct comparison of reconstruction quality on PAM data against published performances.

### Compression pipeline

Any recordings that were originally recorded as stereo were downmixed to mono by averaging channels before compression.

For neural codec compression, long recordings were processed in 30-second chunks to manage GPU memory, encoding and decoding each chunk independently before concatenating the reconstructed segments. Reconstructed audio was resampled back to the dataset’s native sampling rate after decoding, and reconstruction quality metrics were computed at this rate. This restricts evaluation to the frequency range present in the original recordings, ensuring that codec artefacts introduced above the original Nyquist frequency do not confound the reconstruction quality estimates.

Compression and decompression times were recorded for each file and expressed as a real-time factor (RTF), defined as the ratio of processing time to audio duration. Compression with neural codecs (EnCodec and DAC) was performed on an NVIDIA L40S GPU to leverage GPU acceleration for faster processing. Compression with conventional codecs (MP3 and Opus) was performed on CPU, as these codecs do not support GPU acceleration. Cases where GPU memory was insufficient fell back to CPU, and these files were excluded from timing analysis.

### Reconstruction quality metrics

Reconstruction quality was evaluated to objectively assess how faithfully each codec preserves PAM audio at waveform and spectrograms level, and to compare results against published codec performance on speech, music, and environmental sounds.

Two complementary metrics were computed for all audio files, Scale-Invariant Signal-to-Noise Ratio (SI-SNR) and Short-time Fourier Transform Distance (STFT distance). These metrics were selected to enable direct comparison with published codec performances.

Scale-Invariant Signal-to-Noise Ratio (SI-SNR) (26) measures the global distance between original and reconstructed waveforms in the time domain, normalised for amplitude differences between the two signals. Higher SI-SNR indicates better waveform and phase fidelity. SI-SNR is computed following Le Roux et al. (26).

STFT distance (17) measures the mean absolute difference between the log-magnitude spectrograms of the original and reconstructed audio across multiple analysis window sizes. Lower STFT distance indicates better spectral fidelity. STFT distance is computed following Yamamoto et al. (27) with window sizes following Kumar et al. (17).

Metrics were computed on whole recordings and aggregated across files for each codec and bitrate combination, reporting the mean and standard deviation of SI-SNR and STFT distance.

### Downstream species identification

Reconstruction quality metrics assess audio waveform and spectral fidelity but do not directly measure the impact of compression on downstream PAM analyses. Here, we explored whether compression impacted how well species could be identified from their vocalisations using BirdNET-based models.

#### Dataset splits

For the Northeastern Birds dataset, one-hour recordings were segmented into non-overlapping 3-second windows and a per-species temporal split was applied, allocating the earliest 80% of positive windows for each species to training and the latest 20% to test, ensuring the classifier is evaluated on recordings collected after the training period and preventing temporal leakage.

For AnuraSet, the predefined split provided in the pre-processed dataset by Cañas et al. (19) was used, in which one-minute recordings were partitioned using a 70/30 ratio to preserve class distribution while preventing data leakage between clips from the same recording, yielding 62,191 training clips and 31,187 test clips.

For the Lemur dataset, all recordings from the three recorders were combined chronologically, and a global temporal split was applied, allocating the earliest 80% of roar and no-roar windows to training and the latest 20% to test, preserving class balance and preventing temporal leakage.

These fixed splits were used consistently across both pre-trained and transfer-learned classifier evaluation.

#### Pre-trained classifier

We ran BirdNET v2.4 on original and reconstructed recordings from the Northeastern Birds dataset to evaluate the impact of compression on pre-trained species vocalisation identification models. Comparable pre-trained classification models for species in the other datasets do not exist.

BirdNET produces a confidence score for each 3-second window and species. Area Under the Receiver Operating Characteristic curve (ROC-AUC, hereafter AUC) was chosen as a threshold-independent metric of performance. To obtain a continuous score for each positive and negative sample, we ran BirdNET at a near-zero threshold of 0.01 to retain detection scores across all species and windows. We additionally computed F1-score, precision, and recall with per-species optimal thresholds derived from maximising F1 on the original uncompressed audio.

We evaluated classifier performance on the same temporal test split used by the transfer-learned classifiers, ensuring direct comparability between the two approaches. For each species, a binary test set was extracted from all 3-second windows temporally overlapping with positive annotations for that species and all unannotated background windows. BirdNET confidence scores were retrieved for each window in the test set, with missing detections assigned a score of zero. Per-species AUC, F1-score, precision, and recall were computed for all species with at least 10 positive windows, and macro metrics were computed as the unweighted mean across species, giving equal weight to each species regardless of annotation density.

#### Transfer learning classifiers

For each dataset, we compared two types of transfer-learned classifiers: (i) models trained on original uncompressed audio embeddings and tested on each compressed codec and bitrate condition, and (ii) models trained separately for each codec and bitrate condition using compressed audio embeddings and tested on the same compressed condition. The first approach measures performance degradation under realistic deployment conditions, where a classifier trained on original audio is applied to compressed recordings. The second one measures whether re-training models on compressed audio can recover performance loss. On all three datasets, BirdNET v2.4 was used to extract a 1024-dimensional embedding for each 3-second audio window, following Kath et al. (28). For the multispecies datasets (AnuraSet and Northeastern Birds), we trained one binary logistic regression classifier per species using One-vs-the-rest (OvR) multiclass strategy, producing one model object with *n_species_* LogisticRegression instances inside it. Each binary classifier of a species distinguishes segments containing calls from that species from all other segments. For the single-species lemur dataset, we trained a single binary classifier to distinguish segments annotated as ‘roar’ from those annotated as ‘no-roar’.

In all cases, L2 regularisation (*C* = 1.0) and a maximum of 1000 iterations were used. Embeddings were standardised using a StandardScaler fitted on the training set, ensuring all embedding dimensions contribute equally to the logistic regression classifier.

For the Northeastern Birds dataset and AnuraSet, each species classifier was trained on the positive training windows for that species, with all remaining training windows, including unannotated background windows and training windows positive for other species, used as negative samples. The same construction was applied to the test set, using the positive test windows for species *s* and all remaining test windows as negatives. For the Lemur dataset, windows overlapping with a roar annotation were treated as positive samples and windows overlapping with a no-roar annotation as negative samples, for both training and test sets.

## 3 Results

### Computational efficiency

Neural codecs (EnCodec, DAC) processed audio substantially faster than real-time on GPU across all evaluated bitrates (Table 2). EnCodec achieved combined RTFs of 138-249 × compared to 33-47 × for DAC, making EnCodec approximately five times faster at comparable bitrates. EnCodec decoded slightly slower than it encoded (decode/encode ratio = 1.16), whereas DAC decoded faster than it encoded (ratio = 0.68).

**Table 2:**
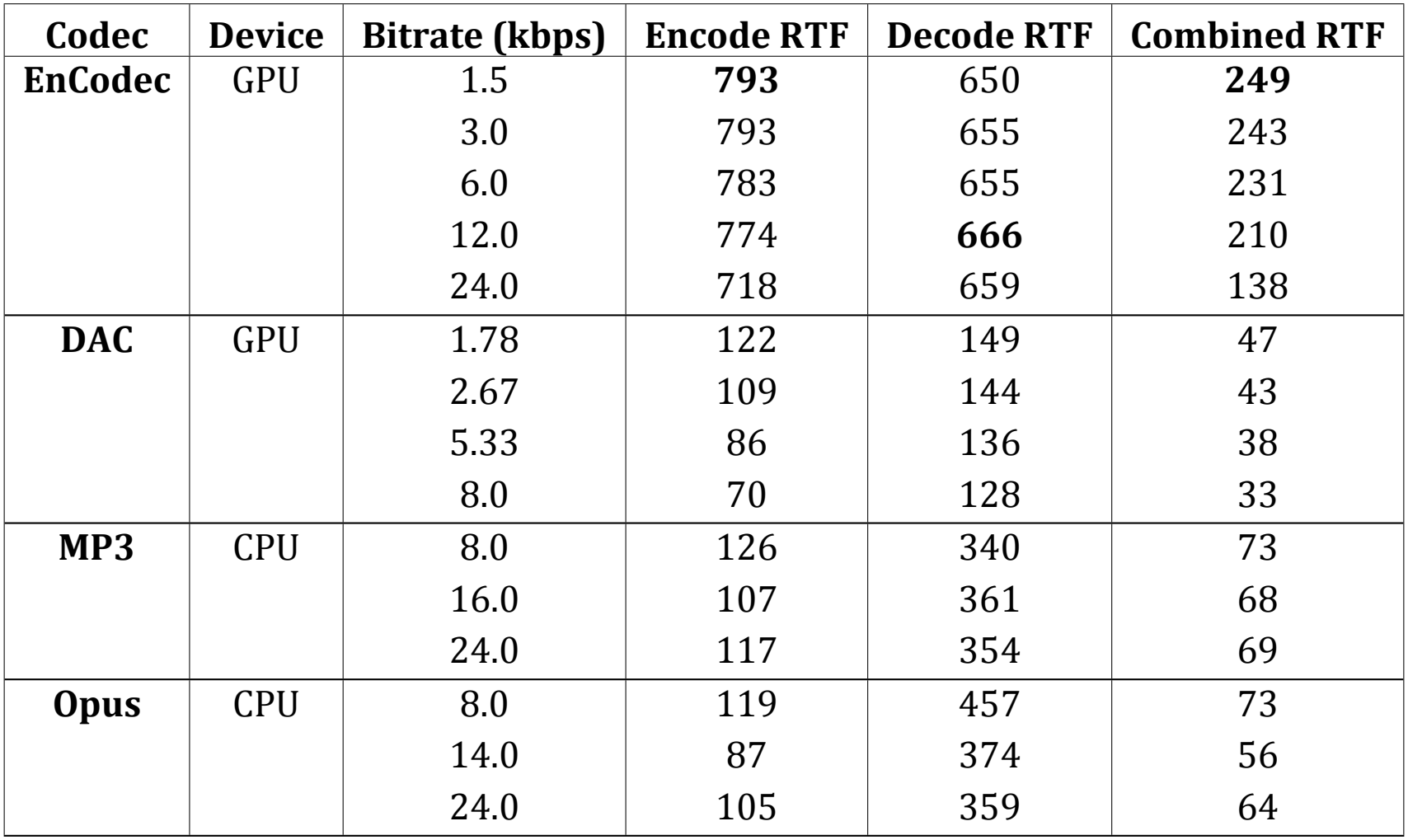
Mean real-time factors (RTF) for encoding, decoding, and combined processing across all evaluated codecs and bitrates. RTF is defined as the ratio of audio duration to processing time. Higher values indicate faster-than-real-time processing. EnCodec and DAC were evaluated on an NVIDIA L40S GPU, while MP3 and Opus were evaluated on CPU. Files where GPU memory was insufficient and processing fell back to CPU were excluded from EnCodec and DAC timing analysis.

MP3 and Opus are evaluated on CPU and achieved similar combined RTFs of 56–73 × and 68–73 × respectively, though these are not directly comparable to the neural codec figures given the differences in hardware.

### PAM data reconstruction fidelity

We first evaluated how well each codec could reconstruct PAM data from each of the datasets and compared our findings with published values for how EnCodec, DAC, and Opus performed on general audio datasets dominated by audio types such as speech and music (Table 3).

**Table 3:** Mean reconstruction quality metrics (SI-SNR and STFT distance) across all evaluated codecs, bitrates, and datasets. Higher SI-SNR and lower STFT distance indicate better reconstruction quality. Conventional codecs generally achieved higher SI-SNR than neural codecs across all datasets, though their advantage on STFT distance was less consistent. At the lowest evaluated bitrates, neural codecs achieved competitive or superior STFT distance compared to conventional codecs.

| **Codec** | **Bitrate (kbps)** | **SI-SNR (dB)** |  |  |  | **STFT distance** |  |  |  |
|  |  | Published | Anura Set | Northeastern Birds | Lemur | Published | Anura Set | Northeastern Birds | Lemur |
|---|---|---|---|---|---|---|---|---|---|
| EnCodec | 1.5 | -0.02 | -25.6 | 0.0 | -18.2 | 4.30 | 7.56 | 5.27 | 12.77 |
|  | 3.0 | 2.94 | -19.4 | 2.8 | -15.1 | 4.19 | 7.07 | 4.85 | 12.38 |
|  | 6.0 | 5.99 | -13.1 | 5.7 | -11.1 | 4.10 | 6.86 | 4.52 | 12.24 |
|  | 12.0 | 8.36 | -9.5 | 8.6 | -8.2 | 4.02 | 6.68 | 4.27 | 12.09 |
|  | 24.0 | 9.59 | -8.5 | 10.5 | -6.6 | 3.97 | 6.61 | 4.10 | 11.90 |
| DAC | 1.78 | 2.16 | -16.4 | -3.3 | -19.1 | 1.95 | 8.41 | 6.19 | 7.47 |
|  | 2.67 | 4.41 | -11.4 | -2.0 | -14.8 | 1.85 | 7.46 | 6.12 | 7.34 |
|  | 5.33 | 8.13 | -4.7 | 0.4 | -10.8 | 1.69 | 6.76 | 5.96 | 7.16 |
|  | 8.00 | 10.75 | -1.7 | 1.5 | -8.7 | 1.60 | 6.44 | 5.85 | 7.02 |
| MP3 | 8.00 | — | 2.0 | 18.6 | 2.5 | — | 16.85 | 5.97 | 17.19 |
|  | 16.00 | — | 5.5 | **19.1** | **3.7** | — | 12.62 | 5.05 | 14.51 |
|  | 24.00 | — | 6.6 | 19.0 | 3.5 | — | 11.64 | 4.88 | 13.96 |
| Opus | 8.00 | 5.68 | -19.2 | 5.2 | -7.6 | 5.72 | 18.19 | 6.67 | 20.16 |
|  | 14.00 | 8.02 | 0.9 | 8.4 | -3.0 | 2.14 | 6.08 | 3.88 | 7.41 |
|  | 24.00 | **11.65** | **7.1** | 11.9 | 2.0 | **1.90** | **5.19** | **3.39** | 6.77 |

For all three datasets and codecs, reconstruction quality improved with increasing bitrate, though gains were non-linear and plateaued at higher bitrates. For instance, on AnuraSet, EnCodec’s SI-SNR improved by 6.2 dB between 1.5 and 3.0 kbps, but by only 1.0 dB between 12.0 and 24.0 kbps.

Conventional codecs generally achieved higher SI-SNR than neural codecs across almost all datasets and bitrates. However, the comparison between conventional and neural codecs was less clear when looking at STFT distance.

At 24.0 kbps, Opus achieved lower STFT distance than EnCodec on Northeastern Birds and AnuraSet, while MP3 showed higher STFT distance than EnCodec on AnuraSet and Lemur. At lower bitrates (6.0–8.0 kbps), neural codecs achieved lower STFT distance than conventional codecs across most datasets, except Northeastern Birds, where MP3 marginally outperformed DAC at 8.0 kbps.

The relative performance of the two neural codecs varied by dataset. On AnuraSet and Lemur, DAC outperformed EnCodec at comparable bitrates on both metrics. On Northeastern Birds, the pattern reversed, with EnCodec achieving higher SI-SNR and lower STFT distance than DAC.

For the two datasets collected from tropical biomes (AnuraSet, Lemur), EnCodec, DAC, and Opus yielded lower reconstruction qualities than published performances on general audio datasets. For the temperate dataset (Northeastern Birds), reconstruction fidelities were much closer to published performances on speech- and music-dominated audio datasets.

STFT distance reflected a similar trend where reconstruction fidelity of Northeastern Birds was comparable to general audio datasets.

### Post-compression species detection with BirdNET

To understand how audio compression might impact downstream ecological analyses, we evaluated the performance of a pre-trained BirdNET model on the Northeastern Birds dataset. We found that AUC decreased across all codecs and bitrates, with performance penalties ranging from 3.8% to 40.4% (Fig 1A).

**Fig 1.**
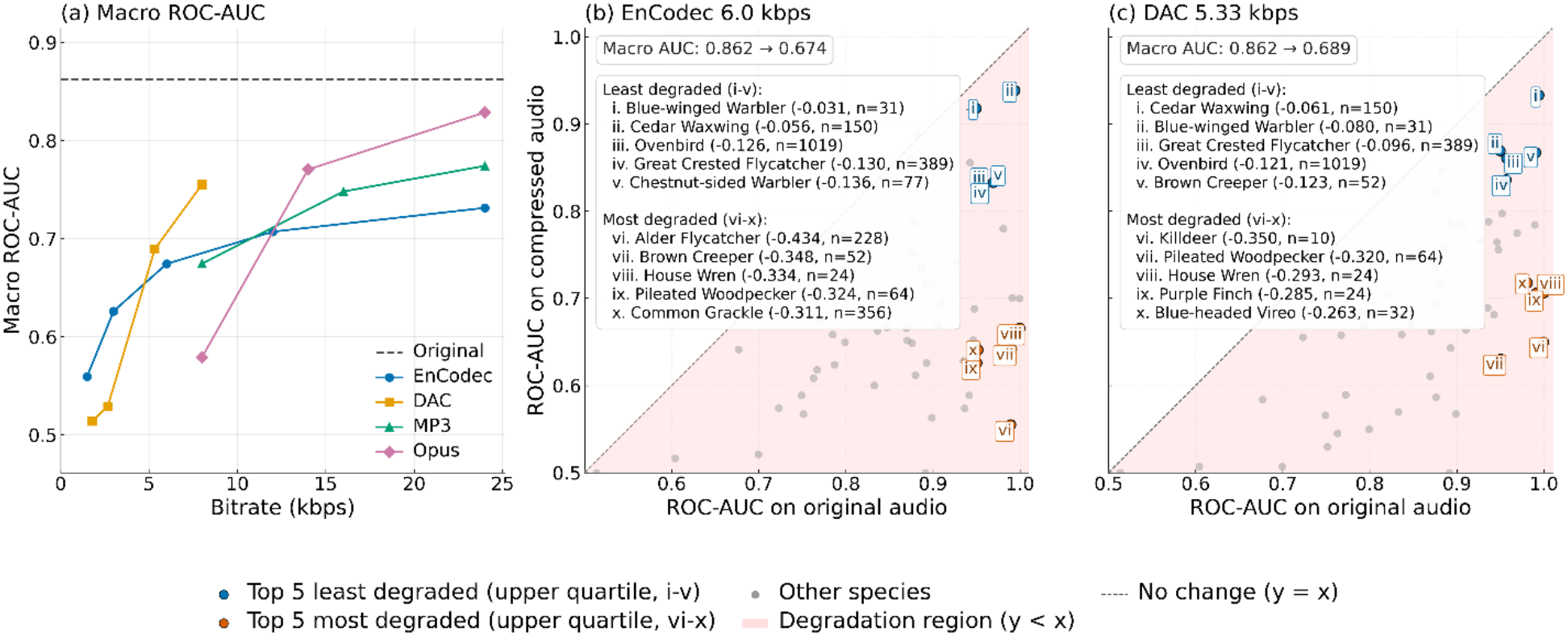
AUC performance of the pre-trained BirdNET model under compression. (a) Macro ROC-AUC against bitrate for EnCodec (blue), DAC (orange), MP3 (green), Opus (pink). (b) Per-species ROC-AUC performance on compressed vs original audio for EnCodec at 6.0 kbps. (c) As (b) for DAC at 5.33 kbps. In (b) and (c), each point is one species, and the dashed diagonal line marks no change, so points below it were degraded by compression. Blue points (i-v) and red points (vi-x) mark the five least and five most degraded species in the upper quartile of the original AUC. The species among the five least and five most degraded species were similar across the two neural codecs.

Performance of the pre-trained BirdNET model varied across species (0.50 to 1.00 AUC on raw audio). Even at very low bitrates (e.g., EnCodec 6kbps), the performance of BirdNET for certain species was only slightly decreased (e.g., Blue-winged Warbler, from 0.95 to 0.92 AUC). Conversely, for Alder Flycatcher, the same level of compression reduced BirdNET performance much more drastically (from 0.99 to 0.56 AUC).

The patterns of which species were impacted the most and least were similar across both neural codecs. Blue-winged Warbler, Cedar Waxwing, Ovenbird, and Great Crested Flycatcher were among the top five least affected species for both codecs, whereas House Wren and Pileated Woodpecker were among the top five most affected species for both codecs (Fig 1B and 1C).

### Post-compression species detection with BirdNET fine-tuned on raw audio

To improve both the performance and taxonomic coverage of pre-trained models (especially for non-bird species), species detection models are often fine-tuned using transfer learning (29). We transfer-learned BirdNET on raw audio from each dataset and tested the performance of the fine-tuned species classifiers on held-out compressed PAM data (Fig 2).

**Fig 2.**
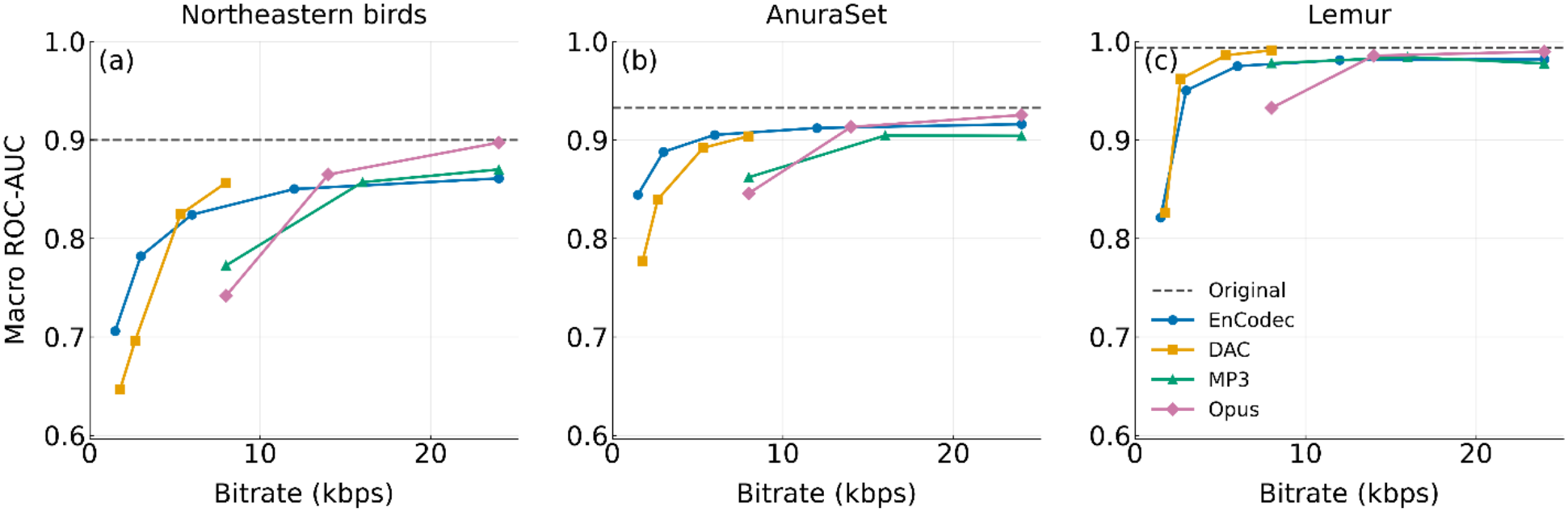
AUC performance of the transfer-learned classifiers trained on raw audio under compression. Macro AUC evaluated on raw audio (grey dashed line) and on audio compressed with EnCodec, DAC, MP3, and Opus, across bitrates for (a) Northeastern Birds, (b) AnuraSet, and (c) Lemur. Transfer-learned classifiers trained on original audio showed a consistent crossover pattern in AUC, with conventional codecs outperforming neural codecs at high bitrates and neural codecs outperforming conventional codecs at low bitrates across all three datasets.

As with the pre-trained model, across all evaluated codecs, datasets, and classifiers performance improved with increasing bitrate, although gains diminished at higher bitrates. For instance, EnCodec’s AUC on Northeastern Birds improved by 0.147 between 1.5 and 3.0 kbps, but by only 0.004 between 12.0 and 24.0 kbps.

Across all three datasets, at the highest bitrate (24.0 kbps), conventional codecs outperformed neural codecs. However, at lower bitrates (EnCodec 6.0 kbps, DAC 8.0 kbps) neural codecs outperformed conventional codecs.

Relative AUC drops across codecs and bitrates ranged from 0.3% to 28.2% on Northeastern Birds, 0.8% to 16.6% on AnuraSet, and 0.3% to 16.9% on Lemur. The post-compression performance of the transfer learned BirdNET model on Northeastern Birds was better than what was achieved when using the pre-trained classifier.

Compression affected recall and precision differently across datasets (S1 Fig). On Northeastern Birds and AnuraSet, recall generally declined more steeply than precision under compression. For example, on Northeastern Birds, EnCodec at 24.0 kbps showed a 43.5% drop in recall, compared with a 19.6% drop in precision. On Lemur, this pattern was less consistent, with precision declining more than recall for EnCodec at several bitrates.

Despite the declines, classifiers still retained relatively good performance even at the lowest evaluated bitrates. For example, the transfer-learned classifier achieved an AUC of 0.706 on Northeastern Birds and 0.844 on AnuraSet on EnCodec at 1.5 kbps, compared with baselines of 0.900 and 0.932 on original audio, respectively.

### Post-compression species detection with BirdNET fine-tuned on compressed audio

We explored whether fine-tuning BirdNET on compressed audio and testing it on held-out compressed audio from each dataset, codec, and bitrate mitigated performance loss by reducing the domain shift between train and test data for species classifiers.

Compared to BirdNET models fine-tuned on raw audio, fine-tuning BirdNET using compressed data improved AUC across all evaluated conditions on Northeastern Birds and AnuraSet, and almost all conditions for Lemur (Fig 3). In almost all cases, model performance improved more when considering each codec used at its lowest bitrate (−0.004-0.133 *ΔAUC*) compared to its highest bitrate (*-*0.002-0.027 *ΔAUC)*.

**Fig 3.**
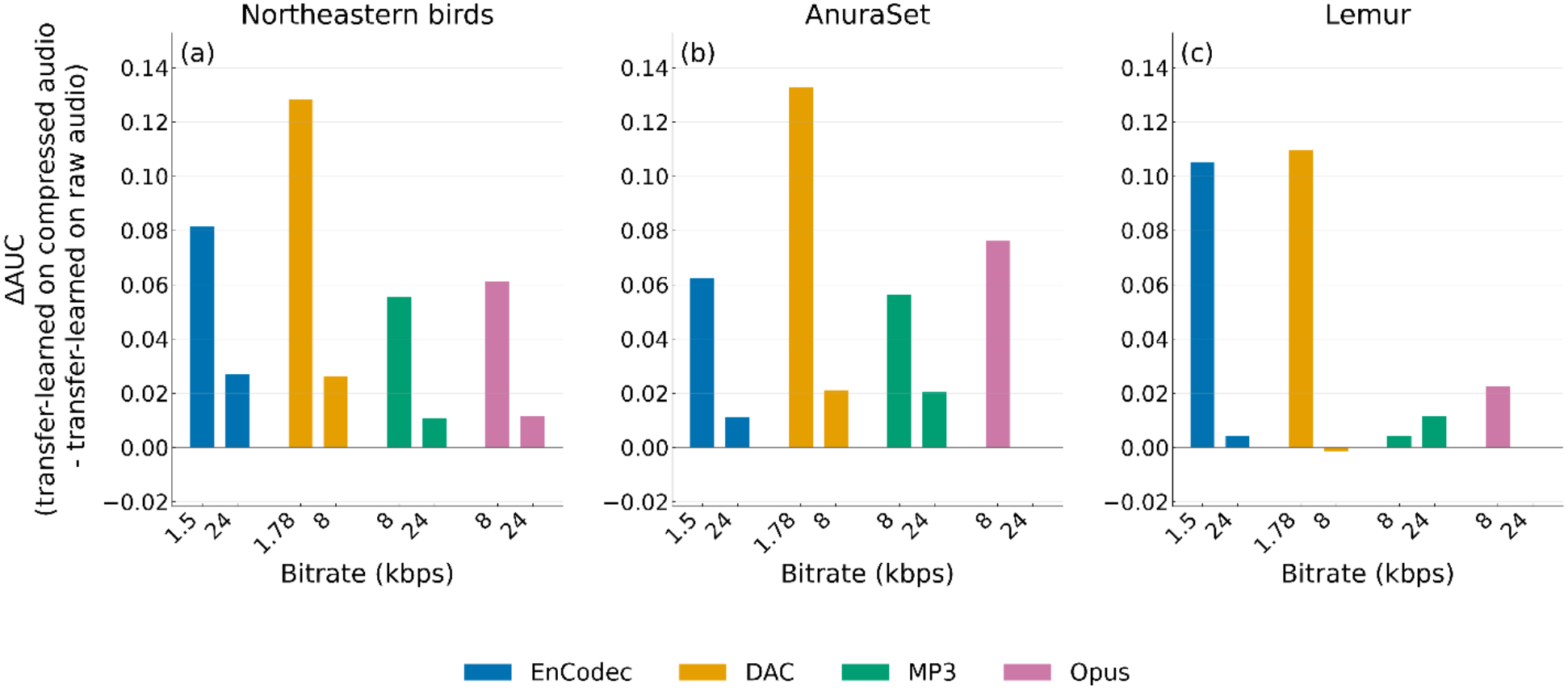
Improvement in macro AUC following transfer learning on compressed audio. The change in macro AUC (Δ = AUC_train-comp_ ― AUC_train-orig_) for (a) Northeastern Birds, (b) AnuraSet, and (c) Lemur, at the lowest and highest evaluated bitrate per codec. Positive values indicate that training on compressed audio improved classification performance relative to a classifier trained on original uncompressed audio and evaluated on the same compressed condition.

### Variability in the impact of compression on species and vocalisations

Compression impacted individual vocalisations for species in a highly non-uniform way (Fig 4). Looking at how classifier output confidence changed for specific vocalisations after compression allows us to investigate this variability further. As the only dataset where evaluation of pre-trained BirdNET was possible, we focus here on Northeastern Birds.

**Fig 4.**
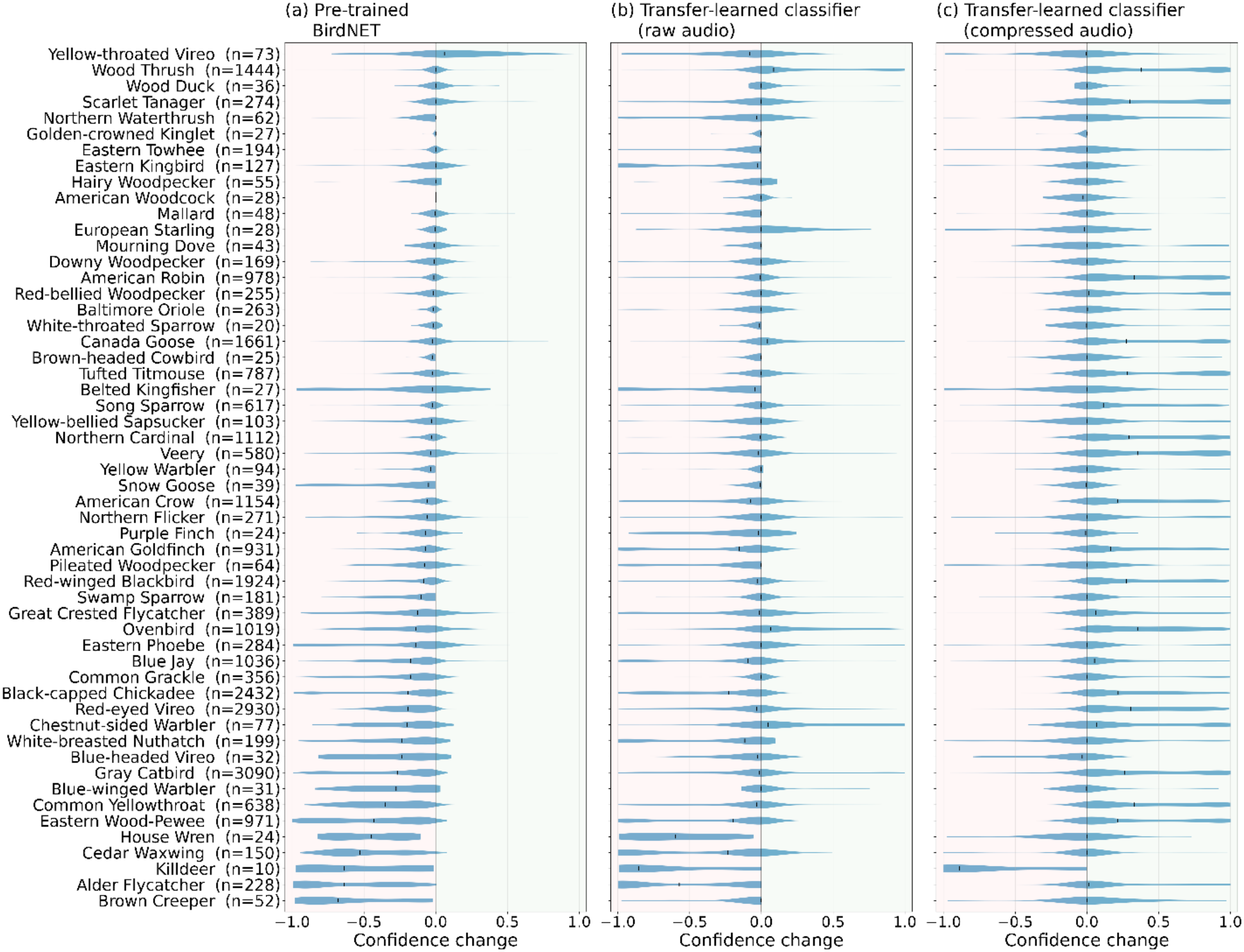
Change in species detection confidence under compression. Distributions of per-positive window confidence change (compressed minus original audio) across Northeastern Birds for EnCodec at 6 kbps, using (a) pre-trained classifier, (b) transfer-learned classifier (raw audio), and (c) transfer-learned classifier (compressed audio). Each violin shows the distribution of confidence change for one species, across that species’ positive test windows. Negative values indicate reduced confidence.

Balancing computational complexity, reconstruction fidelity, and compression ratio, we report results for EnCodec at 6 kbps, though findings were similar for other codecs and bitrates.

Using pre-trained BirdNET, the median classifier confidence shift for a given vocalisation was −0.043, with 26 of 54 species showing shifts below −0.05 and most species exhibiting long negative tails. Confidence shifts were smaller for the fine-tuned BirdNET classifier trained on raw audio (median: −0.005), with 11 species showing shifts below −0.05. For the classifier trained on compressed audio, the median shift was 0.000, with only one species showing a shift below −0.05.

Preliminary visual inspection of a random subset of spectrograms revealed no obvious acoustic features or compression artefacts that would help predict the impact of compression on species detection model outputs.

## 4 Discussion

We found that PAM data reconstruction fidelity was lower than published values for the same codecs on datasets that are dominated by speech, music, and environmental sounds (17). The drop in fidelity was larger for AnuraSet and Lemur than for Northeastern Birds, hinting that the complexity and information density of tropical soundscapes may pose a challenge to both conventional and neural compression approaches. Investigating the link between reconstruction fidelity and measures of soundscape complexity or structure (e.g., using soundscape indices (30)) could help guide how to match codecs and bitrates to desired performance profiles for a given PAM dataset.

When considering species classification performance, a crossover pattern emerged across bitrates. While conventional codecs (MP3, Opus) preserved classification performance best at high bitrates, neural codecs (DAC, EnCodec) were more effective at lower bitrates. This pattern reflects other studies finding that conventional codecs perform poorly for PAM data at low bitrates (14). One reason could be that conventional codecs reduce the maximum encoded frequency at lower bitrates, potentially discarding high-frequency information important for species identification. In contrast, neural codecs retain their full operating bandwidth regardless of bitrate, and the quantisation error introduced by smaller codebooks may have less of an impact on species detectability.

Species classification performance was also dependent on how classifiers were trained. Transfer-learned classifiers were more robust than pre-trained BirdNET across all evaluated codecs and bitrates. Training classifiers on compressed audio provided an additional boost over transfer learning on raw audio, particularly at the lowest bitrates. Compression consistently reduced recall more than precision, suggesting that classifiers become more conservative when evaluated on compressed audio. Our findings suggest that prior work evaluating the impact of MP3 on species detection (15) may generalise to neural codecs (DAC, EnCodec) and modern conventional codecs (Opus). These results highlight the importance of ensuring that the domain shift between training and deployment data is minimised where possible to extract the best performance from species classification models.

We found significant variability in the impact of compression on species detection performance both between and within datasets. Furthermore, preliminary investigations found no obvious link between species vocalisations that were most or least impacted by compression artefacts. The variability and unpredictability of species detectability could introduce biases for downstream ecological analyses, especially where species or communities are compared across space and time. Nonetheless, species detectability with AI models – even without data compression – is highly variable across taxa and datasets (31), and our results simply indicate that compression changes the direction of these biases. We continue to advocate for thorough characterisation (and where possible correction for) biases rather than assuming that any PAM data products can be unbiased.

Beyond reconstruction fidelity or impacts on species detectability, computational efficiency is an important operational consideration. Neural codecs compressed PAM data orders of magnitude faster than conventional codecs, making them more suitable for processing of large datasets or real-time compression of data from large sensor networks. As well as increasing scalability, more efficient codecs may also increase the accessibility of PAM data compression (32). However, we only evaluated neural codecs with server GPU acceleration, and there may be additional challenges when deploying them on inexpensive servers or resource-constrained edge devices (without significant architectural changes) (33).

## 5 Conclusion and recommendations

In this study, we evaluated whether pre-trained lossy neural audio codecs can serve as a viable compression strategy for PAM audio. Reconstruction fidelity on PAM recordings was lower than reported for speech and music, and compression reduced species detectability for all codecs, most severely at ultra-low bitrates, although losses were modest at moderate and high bitrates. Conventional codecs preserved detection performance better at higher bitrates, whereas neural codecs outperformed them at lower bitrates. Transfer-learned species classifiers were more robust than pre-trained BirdNET, and training classifiers on compressed audio provided an additional boost in performance. Neural codecs are therefore a viable option for PAM, but the choice of codec and bitrate requires a balance between bitrate, reconstruction quality, classifier performance, and the development and evaluation effort or budget available.

Based on these findings, we offer the following recommendations for practitioners considering neural audio compression for PAM applications.

- At 24 kbps, the conventional codec Opus is recommended as it achieves very high reconstruction fidelity and preserves species classifier performance well across datasets.
- At lower bitrates ( ≤ 8 kbps), neural codecs are preferred over conventional codecs. Of the two neural codecs evaluated, EnCodec is recommended over DAC for PAM applications, as it was significantly more computationally efficient.
- Where possible, avoiding ultra-low bitrates (EnCodec < 6.0 kbps, DAC < 5.33 kbps) is recommended to limit performance losses on automated species detection.
- Where bitrates < 3.0 kbps must be used, training classifiers on compressed audio is further recommended to mitigate compression-induced performance losses.
- Where annotated training data for the target site and taxon are available, fine-tuning species detectors on compressed data is strongly recommended.
- Regardless of the codec and bitrate chosen, practitioners should re-evaluate per-species classifier performance on compressed and reconstructed audio before drawing ecological conclusions, as existing validation performances established on uncompressed data cannot be assumed to transfer.

This study provides the first systematic evaluation of neural audio codecs for PAM workflows, demonstrating that bioacoustic information can be preserved at bitrates far below the operational range of conventional codecs with mitigation strategies. These findings motivate further investigation across a broader range of taxa and habitat types, especially those at a higher frequency, and into the feasibility of deploying neural codec encoders directly on ARU hardware as a practical solution to the data transmission and storage constraints faced by large-scale PAM programmes.

## Acknowledgements

The authors would like to thank everyone involved in collecting, curating, and annotating the datasets used in this study (AnuraSet, Northeastern Birds, and Lemur), for making their data freely and easily accessible for others to use. We would also like to thank BioAcoustic AI for maintaining a bioacoustics dataset list (https://bioacoustic-ai.github.io/bioacoustics-datasets/), which facilitated the discovery of the datasets used in this study.

During the preparation of this work, the co-authors used AI-assisted tools, including large language models (Claude Sonnet 4.6, Gemini 3.5 Flash Lite) for the purpose of editorial refinement, language polishing, and assisting with code drafting. All ideas, research design, and intellectual contributions are originally those of the co-authors. Following the use of these tools, the co-authors reviewed and edited all content and take full responsibility for the content of this work.

## Supporting Information

**S1 Fig.**
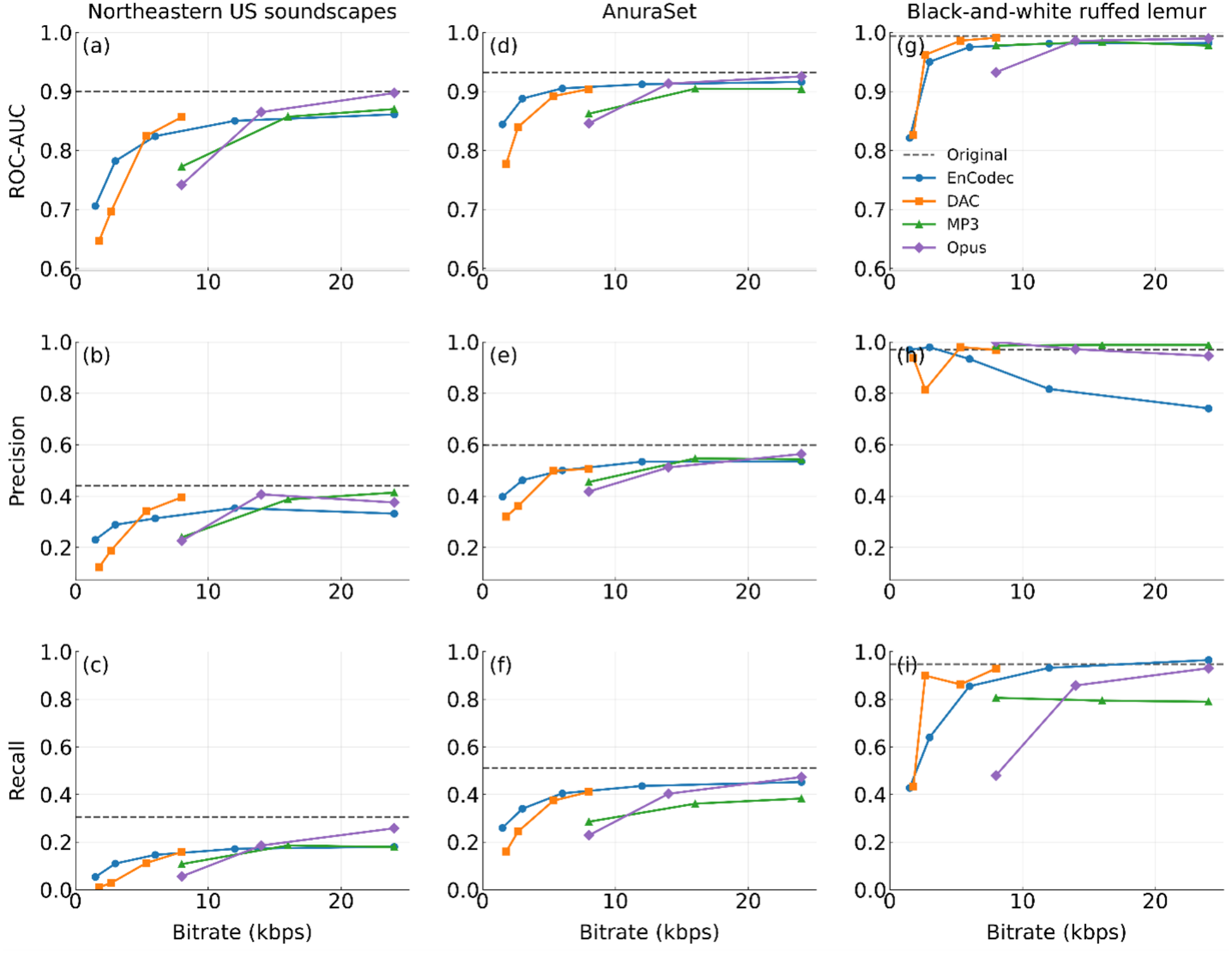
Performance of transfer-learned classifiers trained on raw audio and tested on raw and compressed audio. Macro-averaged AUC (top), precision (middle), and recall (bottom) for (a) Northeastern Birds, (b) AnuraSet, and (c) Lemur. Classifiers were trained on raw audio and tested on raw audio (dotted black line) and on audio compressed with EnCodec, DAC, MP3, and Opus at each bitrate (kbps).

